# Polyploidy provides a mechanism for the repeated origins of tricellular pollen

**DOI:** 10.64898/2026.12.07.772089

**Authors:** Joseph H. Williams, Tonika Birmley

## Abstract

**Premise of the study:** Angiosperm male gametophytes are sexually immature and “bicellular” at the time of pollen dispersal, but precocious production of sperm (the “tricellular” state) has independently evolved > 66 times in some 30% of species. No heritable mechanism for such a shift has ever been demonstrated. Since whole genome duplication (WGD) is widespread and its main phenotypic effects are on cell size and cell cycle duration, we hypothesized polyploidy could enable an evolutionary transition from bicellular to tricellular pollen.

**Methods:** We compared pollen developmental states in 6 single-cytotype diploid (2*n* = 2*x* = 12) and 6 autotetraploid (4*x* = 24) populations of *Galax urceolata*. Conventional methods of staining and microscopy were used to calculate viability, water content, and percentage of tricellular pollen per anther in floral buds and flowers of three ages.

**Results:** Autotetraploids had 96-98% tricellular pollen in young to senescent flowers compared to 24-30% in diploids (*P <* 0.0001). Elevation, population within ploidy, and temperature had no effect. Mature pollen of both cytotypes was dehydrated and with > 72 h longevity. Both had similar floral bud growth rates.

**Conclusions:** WGD enlarges pollen and slows cell divisions, but pollen of autotetraploids had evolved faster development in multiple populations, resulting in near fixation of the tricellular state. WGD provides both the impetus (negative epigenetic effects of larger genome size) and the mechanism (doubled gene dosage) for evolving faster biosynthetic rates in diploid than in haploid pollen, consistent with other studies that show faster post-pollination performance of tricellular than bicellular pollen.

## Introduction

Polyploidy has played an important role in the diversification of land plants, but its phenotypic effects on the haploid, gametophytic phase of the life cycle have been less appreciated. Changes in genome size (GS) have repeatable epigenetic effects on cell size and cell division rate, the so-called nucleotypic effects (Bennett 1972; Doyle and Coate 2019). When GS increase occurs by whole genome duplication (WGD), changes in gene expression arise from doubled gene dosage and, if the progenitor was haploid, the novel potential for allelic interactions. WGD is especially likely to affect development of pollen, the haploid male gametophyte of flowering plants, due to its extremely small and simple body plan. Pollen consists of a one-celled soma that is terminally differentiated (the “vegetative cell”) and a one-celled germline, the “generative cell” that is subsumed as a free cell within the cytoplasm of the vegetative cell. At the time of its dispersal from an anther, the male gametophyte of most angiosperms is described as both “bicellular” and “mature”. But *sexual* maturity of land plant gametophytes, including bicellular gametophytes of angiosperms, occurs after spore or pollen dispersal (Friedman 1999). In bicellular pollen, the generative cell divides to form two free sperm cells after pollination.

Remarkably, some 30% of angiosperms have evolved male gametophytes that produce sperm cells precociously, before pollen is even dispersed from the floral anther (Elfving 1879; Schürhoff 1926; Brewbaker 1967). Species with such “tricellular” pollen have evolved from ancestors with bicellular pollen at least 66 times across unrelated lineages in all major groups of angiosperms (Williams et al. 2014). Among these are some of the most species-rich lineages, such as grasses and asters, whereas reversals to the bicellular state are uncommon and never as progenitors of speciose groups. This seemingly minor shift in the timing of pollen development is hardly trivial, since the bicellular and tricellular states are also associated with major differences in both haploid pollen and diploid sporophyte performance traits (Brewbaker 1967; Hoekstra and Bruinsma 1975, 1978; Mulcahy and Mulcahy 1983; 1988; Torabinejad et al. 1998; Dafni and Firmage 2000; Williams and Brown 2018; Williams and Reese 2019). From the gametophyte perspective, adaptive hypotheses generally highlight a macroevolutionary trade-off in which tricellular pollen confers stronger competitive ability (faster physiological performance) but shorter lifespan; whereas bicellular pollen confers the advantages of longer lifespan (associated with desiccation tolerance) but also weaker competitive ability (Hoekstra and Bruinsma 1978; Lora et al. 2009). The mechanistic basis for the performance-longevity trade-off lies in the association of the tricellular state with high pollen water content, short lifespan, and high metabolic rate, and the converse in bicellular pollen, though there are many exceptions (Williams and Brown 2018).

Experimental tests of evolutionary and developmental hypotheses for the origin of tricellular pollen have not been possible, since species, or even closely related species, rarely display both states (Brewbaker 1967). Pollen cell number is usually conserved at the level of genus or family and was an important taxonomic character before the advent of molecular phylogenetics (Palser 1975). Most, if not all, intraspecific variation was categorized as arising from environmental effects or as artifacts of early or late collection (Maheshwari 1949; Brewbaker 1967). Though environment and floral age might affect phenotypic variation, the timing and duration of the pollen cell cycle is generally actively enforced by a number of genetic and epigenetic traits that arrest pollen development as the anther dries and dehisces (Hackenberg and Twell 2019; Pacini and Dolferus 2019; Huang and Sun 2025; Li et al. 2025a; Shibuta et al. 2026). Pollen developmental arrest (DA) can occur in both the vegetative and generative cells or in the generative cell alone.

The evolutionary transition from bi- to tri-cellular pollen involves extending pollen development to a later stage before pollen DA or anther opening (Fig. 1). This means that either the duration of pollen development must be *prolonged* (Fig. 1A, B), or pollen cell cycles must be *accelerated* (Fig. 1C). The primary phenotypic effect of genome size increase is nucleotypic - it takes more time and energy for larger cells to grow and to divide (Bennett and Smith 1972; Francis et al. 2008; Šímová and Herben 2012; Doyle and Coate 2019). After WGD, larger cells and slower division rates might prolong multicellular anther development more than bicellular pollen development, giving pollen more time to reach the tricellular stage before DA. Prolongation might also occur if WGD causes loss or delay of pollen DA (usually triggered by anther dehydration). The duration of pollen development might also be increased if WGD causes earlier onset of meiosis, but not earlier offset timing, for example if a polyploid had greater cold tolerance than its diploid progenitor, but still flowered at similar times (Fig. 1B).

**Figure 1.**
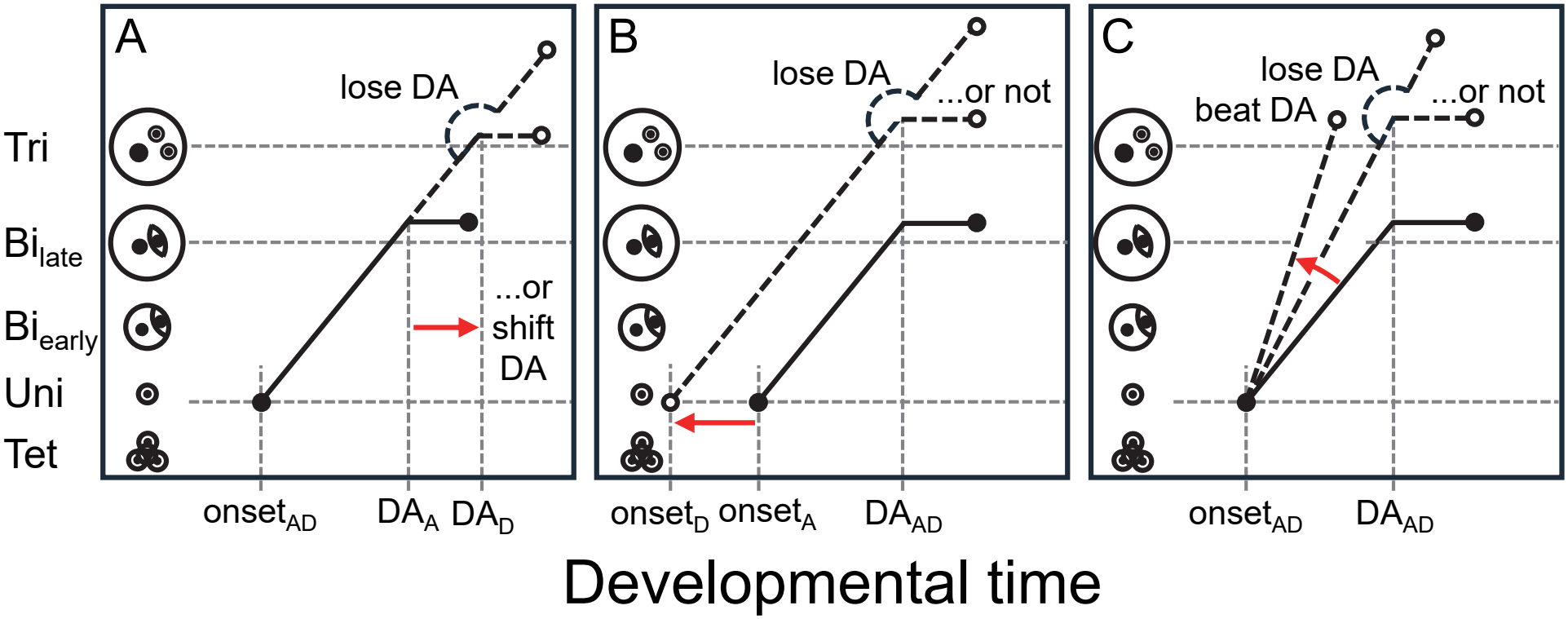
Alternative heterochronic pathways for evolving tricellular pollen. A, B) *Prolongation* of pollen development by delayed offset (A) or earlier onset (B)(sensu Reilly et al. 1997). C) *Acceleration* of pollen development. Ancestral (A) and Descendant (D) timings encompass endpoints of ontogenetic trajectories, denoted by solid and dashed lines, respectively. Male gametophyte development begins after meiosis (Tet, tetrad stage), as a unicellular microspore (Uni), then a small Bicellular microspore (Bi_early_), followed by enlargement, loss of major vacuole, and detachment of the generative cell in mature Bicellular pollen (Bi_late_), followed by division of the generative cell to form two sperm in mature Tricellular (Tri) pollen. Offset timing is determined by either developmental arrest (DA), or if not, then by anther opening (terminal circle). Red arrows highlight changes in rate or duration of the pollen cell cycle. In A) the descendant has either lost DA, or DA_A_ is delayed long enough to allow the tricellular stage to be reached. In B) earlier onset allows tricellular state with or without loss of DA. In C) cell cycle acceleration enables tricellular stage to be reached either before or after DA.

On the other hand, the nucleotypic effects of slower cell growth and division may be rapidly reversed by changes in gene expression associated with increased gene dosage and masking of deleterious recessives, and reversal can even be large enough to cause heterosis for some cell types, especially if the progenitor was haploid (Bennett and Smith 1972; Panchy et al. 2016; Fisher et al. 2018; Williams 2021; Westermann et al. 2024). Post-WGD evolution of faster biosynthetic rates could affect pollen more strongly than sporophytic floral and anther tissues, resulting in *acceleration* of the pollen cell cycle to reach the tricellular stage without changing the duration of development set by the anther (Fig. 1C).

In our recent work on the mixed ploidy species, *Galax urceolata* (Poir.) Brummitt, we found that autotetraploids produced 85% more pollen per flower than diploids (Williams et al., 2026). This was a surprising result since pollen of autotetraploids were 33% larger, and given a pollen size-number trade-off (Vonhof and Harder 1995), we expected fewer, not more, pollen per anther in autotetraploids. We concluded that autotetraploid anthers had evolved faster rates of cell division to produce more and larger pollen precursor (sporogenous) cells. Accelerated development might also extend to the gametophytic cell cycles of neo-diploid pollen (Fig. 1C).

For example, in the mixed ploidy species, *Secale cereale*, the duration of both meiosis and pollen development was shorter in tetraploid cytotypes than that in diploids (Bennett and Smith 1972). All grasses, including both cytotypes of *S. cereale*, have tricellular pollen, a terminal state that would not be altered by faster pollen cell cycles (Fig. 1). But in species with bicellular pollen, faster development could cause earlier generative cell division, and a transition to the tricellular state (Fig. 1C).

We are not aware of any study documenting variation in pollen cell number between plants or populations within a species, nor of an association with polyploidy. In a paper on the embryology of Diapensiaceae, Barbara Palser (1963) intriguingly noted that in *Galax*, “mature pollen grains probably have two cells… and rarely a grain can be found in which the generative cell has divided to form the two male gametes.” Brewbaker’s own study of *G. urceolata* reported pollen to be bicellular, and bicellular pollen is also found within two other genera in the family (Palser 1963; Brewbaker 1967). No reference to ploidy level of specimens was made in either study. In our preliminary work on *G. urceolata* plants, we also observed variability in the production of bicellular and tricellular pollen, but that variation seemed to depend on ploidy level. Since autotetraploids have originated many times within *G. urceolata* (Servick et al. 2015), such a progenitor-derivative system could provide insight into early and repeatable steps in the origin of tricellular pollen from a bicellular ancestor.

In this study, we surveyed six single-cytotype populations each of diploids and autotetraploids of *G. urceolata.* We collected anthers at four stages of floral development, from pre-anthesis to senescence to answer the following questions: 1) Do tetraploids differ from diploids in the proportion of tricellular pollen grains per anther over floral age? 2) Does heat accumulation during floral bud growth or elevation affect pollen cell number of different cytotypes? 3) Based on simple experiments on pollen grains from newly dehiscent anthers in the field, do pollen grains of different cytotypes differ in water content, viability, and longevity? And finally, 4) Based on bud dimensions along inflorescences, do floral bud growth rates differ between 2*x* and 4*x* plants?

## Methods and Materials

### Study species and sampling

*Galax urceolata* is a mixed ploidy species with diploid (2*n* = 2*x* = 12), triploid (3*x* =18), and tetraploid (4*x* = 24) cytotypes. Most are found in single-cytotype 2*x* or 4*x* populations, which are interdigitated along the southern Appalachian crest in Tennessee and North Carolina (Nesom 1983; Burton and Husband 1999; Servick et al. 2015). The base chromosome number of *Galax* is likely *x* = 6 (Rice et al. 2015), and *G. urceolata* is the sole member of its genus and one of only twenty-two species in the Diapensiaceae (Ericales; WFO: World Flora Online 2026). *Galax urceolata* tetraploids have long been considered autotetraploids, based on similarities to diploids in morphology, ecology, chemistry and genetics (Baldwin, 1941; Soltis 1983; Stebbins 1971; Servick et al. 2015). Below, we refer to pollen of diploids as 1*x* pollen and that of tetraploids as 2*x* pollen.

*Galax urceolata* is a perennial endemic of the southern Appalachian Mountains. It has evergreen leaves, and occurs in dense patches on the forest floor. Both cytotypes flower concurrently at the same elevation (Barringer and Galloway 2017), predominantly from late-May through late-June. The small flowers of *Galax* plants develop acropetally on a racemose inflorescence. Whereas flowers of autotetraploids are 30-40% larger than those of diploids, 2*x* and 4*x* inflorescences produce the same number of flowers and the same number of simultaneously open flowers (Williams et al. 2026).

A total of six diploid (2*x*) and six tetraploid (4*x*) populations were studied in the southeastern Appalachian Mountains, from 5/14/24 to 6/22/24 (Table 1). Populations were chosen based on previous work indicating only a single cytotype was predominant in each (Servick et al., 2015; Williams et al., 2026). We attempted to sample 30 plants of the same cytotype per population along a transect, and to avoid rhizomatous growth, a minimum of 3-5 meters between each plant (final sample sizes in Table 1). Plants in the same general stage of flowering were selected, in which 50-75% of flowers per inflorescence had opened at the time of collection. Buds and flowers were sampled at eight stages of development along each inflorescence (Fig. 2a), and a second bud or flower adjacent to each was collected 48 h later. Buds and flowers were fixed in FAA (1:2:7:10 glacial acetic acid-37% formaldehyde-H2O-95% ethanol) at collection, and then stored in 70% EtOH at 4°C within 36 h.

**Figure 2.**
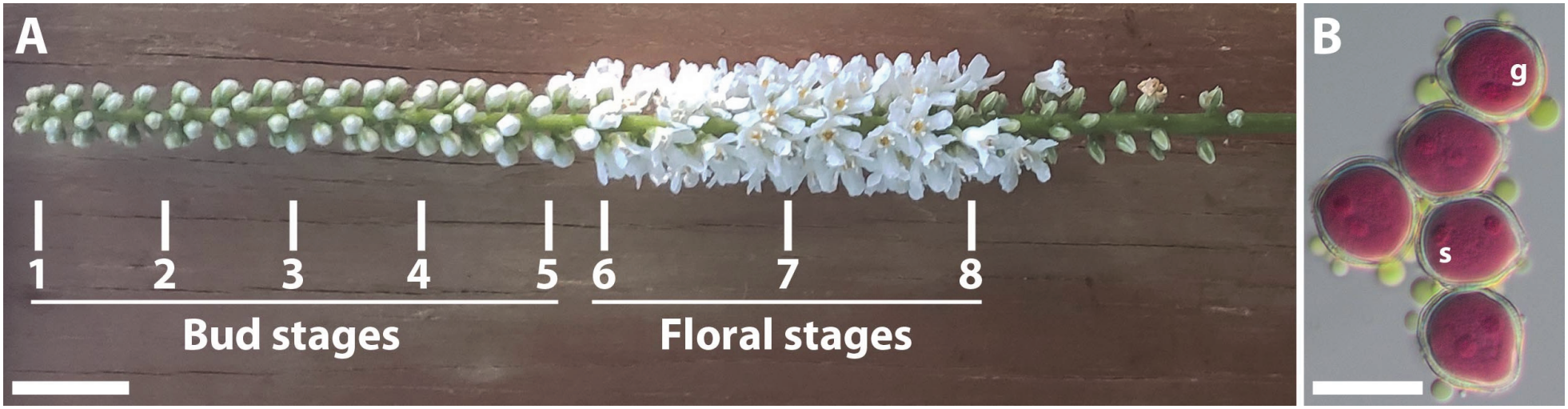
Floral bud, flower, and pollen developmental stages of *Galax urceolata.* A) Bud stages 1-5 are equally spaced from apex to basal-most unopened buds; floral stages range from just opened, to fully opened (midway between stages 6 and 8), to old flowers. Scale bar, 2 cm. B) Pollen grains from a 4*x* anther, showing one bicellular pollen grain with one brightly stained generative nucleus (g), and four tricellular pollen grains, each with two small sperm cells (s). Scale bar, 20 *µ*m.

**Table 1.** Populations of *Galax urceolata* examined in the study. Unless otherwise indicated, all sites are in North Carolina, in the southeast region of the Appalachian Mts. Cytotypes were verified by flow cytometry (Servick et al., 2015, Williams et al., 2026). Julian dates are dates of 2024 fieldwork. Weather data was taken from the nearest weather station to each site. BLR, near Blue Ridge Parkway; GSMNP, Great Smoky Mountain National Park.

| Pop # | Population ID | Cytotype verification | Lat/Long | Elevation | *N* (plants) | Julian dates | Weather Station |
|---|---|---|---|---|---|---|---|
| 7 | Woodfin Valley, BLR | 2*x<sup>b</sup>* | 35.45, -83.09 | 1310 | 15 | 165-167 | Waynesville 1 E, NC |
| 11 | James Lake 1 | 2*x<sup>b</sup>* | 35.76, -81.92 | 340 | 29 | 139-141 | Morgantown, NC |
| 12 | James Lake 2 | 2*x<sup>b</sup>* | 35.76, -81.87 | 340 | 31 | 139-141 | Morgantown, NC |
| 14 | Dupont, TN | 2*x<sup>c</sup>* | 35.82, -83.68 | 427 | 26 | 135-137 | Sevierville, TN |
| 17 | Mt. Jefferson | 2*x<sup>c</sup>* | 36.40, -81.46 | 1402 | 26 | 160-162 | West Jefferson, NC |
| 18 | GSMNP<sup>a</sup> | 2*x<sup>c</sup>* |  | 1521 | 26 | 167-169 | Mt. Leconte, TN |
| 5 | Boone Fork, BLR | 4*x<sup>b</sup>* | 36.12, -81.77 | 1292 | 10 | 154-156 | Boone 1 SE, NC |
| 8 | Art Loeb Tr., BLR | 4*x<sup>b</sup>* | 35.30, -82.88 | 1670 | 20 | 170-172 | Pisgah Forest 3 NE, NC |
| 9 | Mt. Pisgah, BLR | 4*x<sup>b</sup>* | 35.41, -82.75 | 1509 | 31 | 170-172 | Waynesville 1E, NC |
| 10 | Tanawha Tr., BLR | 4*x<sup>b</sup>* | 36.08, -81.82 | 1190 | 31 | 154-156 | Boone 1 SE, NC |
| 15 | South Mt. | 4*x<sup>c</sup>* | 35.36, -81.38 | 432 | 20 | 143-145 | Morgantown, NC |
| 19 | John Rock, BLR | 4*x<sup>c</sup>* | 35.31, -82.86 | 1524 | 23 | 172-174 | Brevard, NC |

<sup>a</sup> Location withheld. <sup>b</sup> Williams et al., 2026. <sup>c</sup> This study.

Elevations of sampled populations varied from 340 to 1,463 m in diploid populations, and 432 to 1,676 m among tetraploid populations (Table 1). Temperatures were recorded over the three days of fieldwork in each population, generally from mid-morning to early afternoon. To assess heat accumulation during development at our sites, we compared field temperatures to those at the nearest weather station. A correction factor was constructed by taking the average of maximum temperatures during 3 days of fieldwork per population and dividing that mean by the average maximum recorded at the nearest weather station for the same three days. The ratio of the field mean to weather station mean was then used as a correction factor to adjust daily weather station data from earlier dates. To calculate heat accumulation during floral development, we summed the mid-points of the min/max daily temperatures recorded from weather stations (after applying the correction factor) over a period of eighteen days prior to and including the day flowers were sampled. We chose 18 days to cover the period of male gametophyte development, which is known to occur over a period of 2-3 weeks in other species (Bennett, 1977; Endress, 1977; Williams et al., 1991). Our own field observations revealed an approximately 12 to 14-day flowering period in diploid and tetraploid populations. In this way, each flower collection was associated with a single estimate of heating degree days (*HDD*).

*HDD* = sum of (daily adjusted min/max midpoints) over 18 days prior to and including the day of collection.

### Flow cytometry

Ploidy level was verified using flow cytometry. Populations 5-12 were previously surveyed by Williams et al. (2026). The same methods were used here to infer ploidy for populations 14-19 (Table 1). Briefly, *Pisum sativum cv. Ctirad* was used as the standard for comparison of peaks and co-chopped with fresh *Galax* leaf material from three individuals per tube. If more than one sample G_1_/G_0_ peak appeared for a tube, leaves were rerun individually.

Samples were chopped in 1 mL of ice-cold Otto I buffer and filtered through a 35 µm mesh. Tubes were centrifuged at 150g for 5 min., the supernatant removed, and 100 µL of ice-cold Otto I buffer added. Tubes were incubated at room temperature for ∼ 30 minutes with occasional shaking before adding 0.8 mL of staining solution, prepared with 2 mL Propidium Iodide/Rnase (BD Pharmingen item # 550825), 20 mL PBS supplemented with 0.2% (w/v) bovine serum albumin, Ph 7.4 (BD Pharmingen stain buffer, item # 554657), and 4 µL β-mercaptoethanol, filtered through a 0.2 µm filter. Based on Williams et al., (2026), we interpreted sample-to-standard peak ratios near 0.30 as diploids, near 0.61 as tetraploids, whereas intermediate peaks were considered to be aneuploid or triploid.

### Bicellular and tricellular pollen counts

After meiosis, each unicellular microspore undergoes mitosis and cytokinesis to form a bicellular male gametophyte (BI_early_; Fig. 1). In BI_late_ stage, the generative cell becomes subsumed within the vegetative cell (the *bicellular state*), followed by division of the generative cell to form two sperm cells (the *tricellular state*). To visualize the number of nuclei per pollen grain (Fig. 2b), pollen from fixed anthers was placed onto a slide and crushed in 20µL of acetocarmine stain and 10% glycerin, before being heated at 58°C for 5 min. *Galax* pollen developmental state (bicellular, tricellular) was assessed in nearly opened buds, and in just-opened, mature, and senescent flowers, which are floral developmental stages 5-8, respectively (Fig. 2a). A total of 35 pollen grains from one anther per bud or flower at each stage, from 20 individual plants in each population was photographed at 400x magnification.

Anthers had begun to dehisce in 89% and 90% of 2*x* and 4*x* floral buds, respectively. For pollen viability assessment, pollen of 2*x* and 4*x* cytotypes were prepared at the same time and viewed in alternating order. Pollen was considered bicellular when the faintly stained vegetative nucleus was accompanied by a single large, ovoid generative nucleus (brightly stained), whereas in tricellular pollen, there were two conspicuous but smaller spheroidal sperm nuclei (Fig. 2b).

Unreduced pollen was seen in both cytotypes, and was excluded based on extreme size and/or 4-aperturate condition. All photographs were taken with a Zeiss Axiocam camera with a Zeiss Axioplan light microscope, and image analyses were done using Zeiss Axiovision v. 8.2 software.

### Pollen hydration index

Pollen undergoes both active and passive dehydration before and during dispersal (Firon et al. 2012). To assess the degree of dehydration before dispersal, we used the Nepi et al. (2001) method, which is a proxy for water content of fresh pollen relative to its maximum, fully hydrated size. Pollen was sampled from an open anther on a mature (stage 7) flower using a toothpick and placed in immersion oil to capture its fresh size. Pollen from the same anther was placed in water and allowed to swell to its maximal size for up to three hours. Up to thirty pollen grains per flower were photographed at 400x magnification under a light microscope (mean *n* = 25). Vegetative cell diameter was measured along the longest (*L*) and shortest (S) axes from inner edges of the pollen wall (Fig. 2b). Volume was then calculated as, *V* = *π* x [(*L* + *S*)/2]^3^/6

A hydration index for pollen of each flower was constructed, as per Nepi et al. (2001):

### *HI_nepi_* = mean *V*_fresh pollen_ / mean *V*_fully hydrated pollen_

With the *HI_nepi_* index, fresh pollen that is large relative to its fully hydrated state (*HI* values from 0.6 to 1) is considered to have relatively high water content, whereas pollen with lower values is considered to have undergone some degree of active dehydration within the anther (Nepi et al., 2001; Franchi et al. 2002). The minimum *HI_nepi_* value cannot be zero, since even severely dehydrated fresh pollen has volume. In studies of fresh pollen that was experimentally fully dehydrated at anthesis, the minimum *HI_nepi_* was generally at least 0.25 (Williams and Brown 2018). Thus, in this study values for fresh pollen of ∼0.25 to ∼0.6 indicate relatively dehydrated pollen, whereas those > 0.6 indicate relatively hydrated pollen.

### Pollen Longevity

To assess pollen longevity, the loss of pollen viability over time was measured. First, a fused corolla-androecium with its five epipetalous anthers was removed from a mature flower in the field and placed in a petri dish kept near room temperature. Then, one anther was removed, squashed, and placed in Alexander’s solution at 0, 10, 24, 36 and 72 hours after collection. The pollen solution was viewed on a slide under a light microscope, and pollen was scored as inviable if its cytoplasm was unstained and/or if it was small or deformed (Westerman et al., 2024). Pollen viability was calculated as one minus the proportion of inviable pollen grains per anther (realized *n* = 46 pollen grains/anther).

### Bud Growth Rates

To compare growth rates of floral buds, buds were collected from inflorescences at six positions – in 4 evenly spaced intervals from the most apical bud that was no longer touching its more apical neighbor (stage 1) to the basal-most bud that had yet to open (stage 5) to the first buds that had just opened (stage 6) (Fig. 2a). Though 4*x* inflorescences are longer than 2*x* inflorescences, the number of flowers on 2*x* and 4*x* inflorescences is the same (Williams et al. 2026), and we chose inflorescences with similar numbers of unopened buds for comparison, thus our demarcation of stages corresponds to equivalent floral positions and so is proportional to developmental time. Buds from one inflorescence from each of five plants in two populations per cytotype were collected and stored in 70% Etoh. A second bud adjacent to the first was collected 48 h later. These were photographed under a stereoscope at 60x magnification to measure bud length (*L*) and width (*W*). Bud volume was calculated as: *V* = *π*\**L*W*^2^/6.

### Statistical Analyses

To compare male gametophyte development of 2*x* and 4*x* cytotypes the response variable was the proportion of total pollen grains per anther that were in the tricellular stage. We examined anthers from four sequential floral ages (stages 5-8; Fig. 2a) per inflorescence, treating floral age/stage as a repeated measure. The repeated measures ANOVA included ploidy, floral stage, and their interaction as fixed effects and plant nested within ploidy as a random effect. Because elevation and HDD might affect the speed or duration of pollen development, both were also included as covariates in the full model. Unless otherwise noted, in this and all analyses below, we also nested population within ploidy as a random effect. For all ANOVA analyses below, we used restricted maximum likelihood (REML) with least squares estimation performed in JMP v. 16.0 (SAS Institute Inc., 2021).

To compare hydration indices of 2*x* and 4*x* cytotypes, we used an ANCOVA, and the response variable, *HI*, was logit transformed for analysis. Because *HI (fresh pollen volume* divided by *fully hydrated volume)* varies with fresh pollen volume (Williams and Brown 2018), log_10_ fresh pollen volume was used as a covariate.

To compare pollen longevities of cytotypes, we assessed pollen viability over time, using a repeated measures design (5 timepoints) with a univariate ANOVA. Five plants per 3 populations of each ploidy were sampled at each of five timepoints. Ploidy and Time were treated as fixed effects and Plant was nested within Ploidy and treated as a random effect. The response variable, pollen viability, was normally distributed.

To compare the growth rates of buds on inflorescences, bud volume was log-transformed and 48 h buds were compared to their neighbor buds collected at 0 h. However, we found that 48 h was not long enough to detect significant bud growth (for 0 versus 48 h, after controlling for developmental stage: *P =* 0.85, 0.89, within 2*x* and 4*x* cytotypes, respectively; Supplementary data Fig. S1). Thus, we treated the 0 h and 48 h collections as replicates, and compared the size distributions of floral buds, taking the log_10_-slope of bud sizes along each inflorescence (developmental stages 1-6) as a measure of relative growth rate. The repeated measures ANOVA model included ploidy, developmental stage, and their interaction as fixed effects, and plant nested within ploidy as a random effect. A significant interaction effect was interpreted as evidence for a difference in relative growth rate.

## Results

### Populations

All but one population in this study were verified as single-cytotype (Table 1). In the otherwise tetraploid population 15, six plants had low pollen viability and/or intermediate FCM values and were removed from the analyses (Table 1). In selecting populations, we attempted to control for elevation by choosing 2*x* and 4*x* populations at similar elevations (Table 1). In fact, the elevation range of both cytotypes was broad and overlapping, with means and 95% confidence intervals for 2*x* and 4*x* populations of 890 m {340, 1521} and 1269 m {432, 1670}, respectively (*P* = 0.23; *N* = 6 populations/cytotype). Importantly, temperature accumulation during flower and pollen development did not differ between the cytotypes (*P* = 0.76; *N* = 6 populations/cytotype). Mean *HDDs* in 2*x* and 4*x* populations were 429 *°C* {372, 486} and 440 *°C* {383, 498}, respectively.

### Pollen cell cycle

Anthers of tetraploids had significantly more pollen that had advanced to the tricellular stage than anthers of diploids in all four floral developmental stages (*P* < 0.0001; Fig. 3; Table 2). In a newly opened flower (“anthesis” in Fig. 3), 95.6% of pollen in tetraploid anthers was tricellular, compared to only 23.9% in diploid anthers. In both cytotypes, the percentage of tricellular pollen increased slightly over developmental time *(P* < 0.0001), and similarly in both cytotypes, as indicated by the lack of an interaction effect (*P* = 0.3701; Table 2). However, the increase in the percentage of tricellular pollen per flower from anthesis to senescence was small, rising by only 5.9% in 2*x* and 2.8% in 4*x* flowers, respectively (Fig. 3).

**Figure 3.**
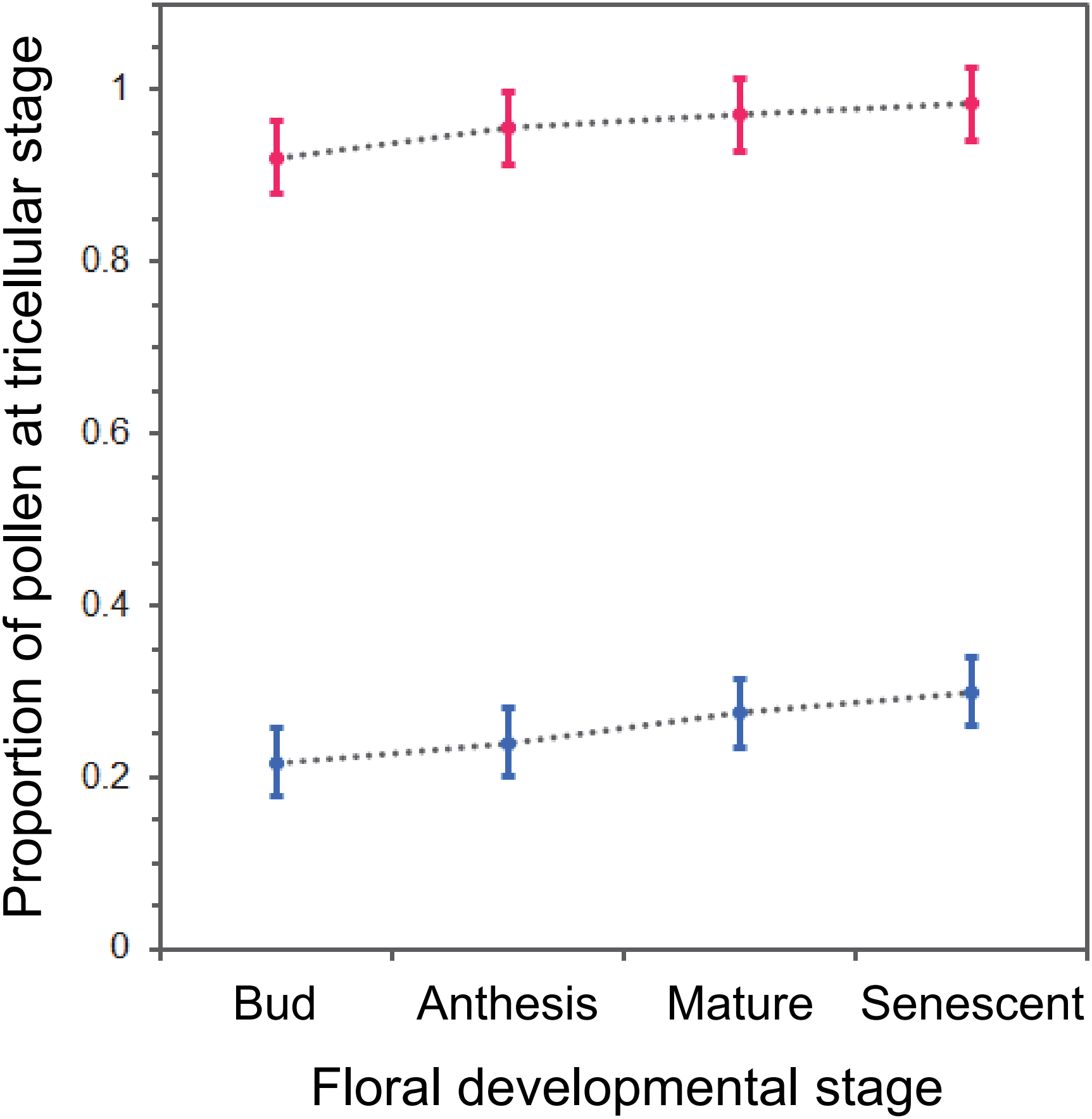
The mean proportion of pollen per anther that had reached the tricellular stage across four sequential floral stages from unopened bud to senescent flower. Diploid populations in blue, tetraploids in red. Filled circles are means, with error bars representing the upper and lower 95% confidence limits.

**Table 2.** ANOVA (reduced model) analysis on proportion of pollen per flower at the tricellular stage (*R^2^*_adj._ *=* 0.95).

| Main effects | *DF* | *Denominator DF* | *F* ratio | Prob > *F* |
|---|---|---|---|---|
| Ploidy | 1 | 15.34 | 679.2084 | **< 0.0001** |
| Stage | 3 | 615.5 | 25.3684 | **< 0.0001** |
| Ploidy*stage | 3 | 615.5 | 1.0494 | 0.3701 |

Temperature accumulation (HDD) and elevation were included in the full model, but these covariates and their interactions with ploidy were not significant (Supplementary Data Table 1a). Dropping these terms improved the model efficiency, reducing the AIC_C_ by 98 points, without loss of explanatory power (*R^2^_adj._* = 0.95 in both models). Importantly, populations within ploidy level contributed only 6.5% of the random variance (Supplementary data Table 1b), whereas variation among individuals within ploidy contributed substantially (46.4%). Taking the 3 open flowers per plant, mean tricellular pollen production ranged from 0 to 65% in diploid plants, and 65 to 100% in tetraploid plants.

### Pollen hydration

The *HI* index was positively associated with initial (fresh) pollen size (*P* < 0.0001; Fig. 4; Supplementary Table S2), with similar slopes for both cytotypes (*HI* x size interaction, *P =* 0.76). After accounting for the effect of fresh pollen volume, the *HI* of pollen from 4*x* flowers not significantly different from that of 2*x* flowers (*P* = 0.081; Fig. 4). The back-transformed, least squares means were *HI_2x_* = 0.427 {0.319, 0.542} and *HI_4x_* = 0.316 {0.250, 0.390}, respectively. All but two plants dispersed pollen with an *HI* index < 0.52, values typical of pollen considered to be strongly dehydrated before dispersal. Note that for any one *HI* value, fresh pollen of 4*x* plants is about 30% larger than fresh pollen of 2*x* plants, consistent with size differences of pollen fixed in FAA (Williams et al. 2026).

**Figure 4.**
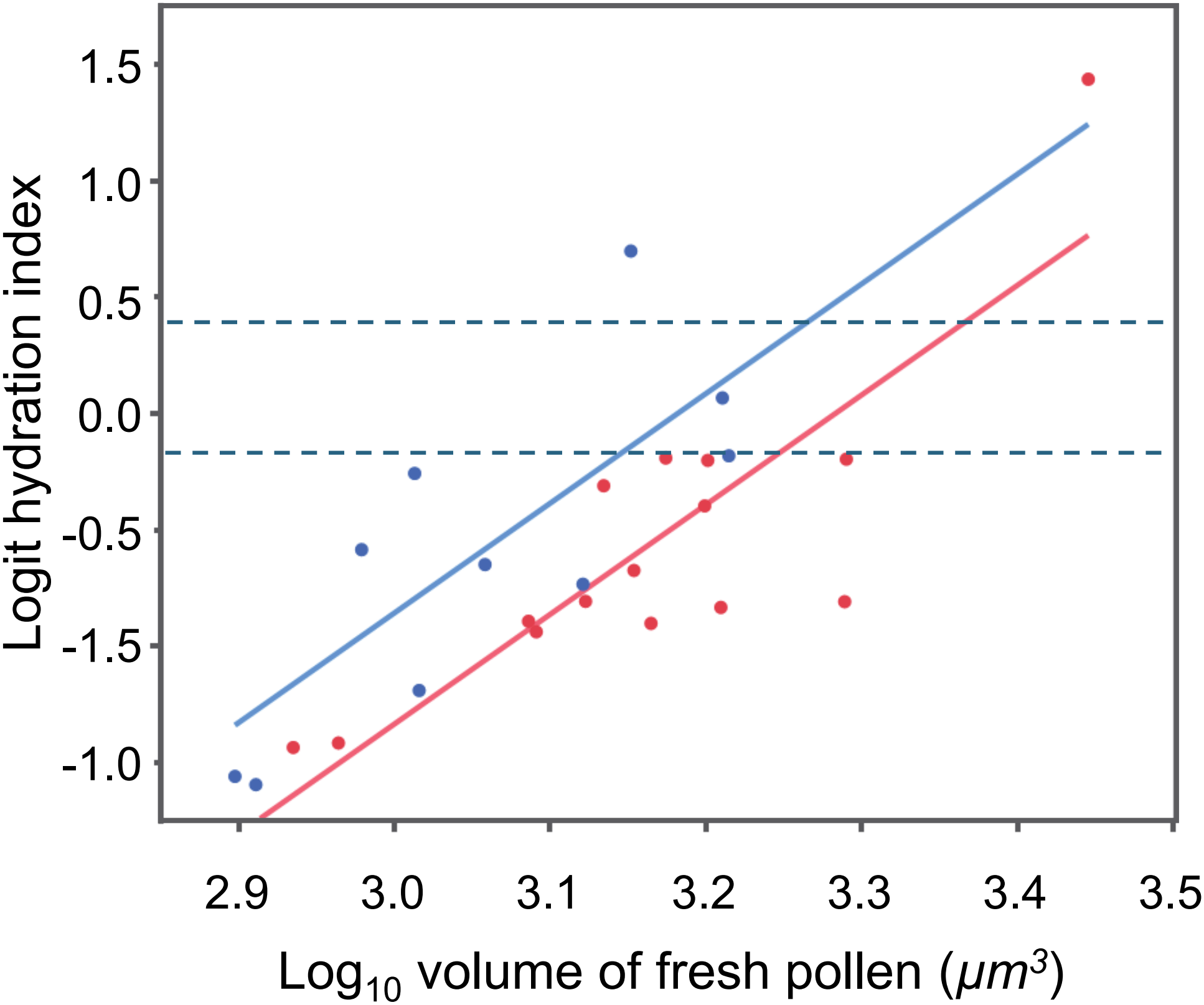
Pollen hydration indices for diploid and tetraploid *Galax urceolata* plants. 1*x* pollen of diploids, blue; 2*x* pollen of tetraploids, red. Logit values of -1.0 and +0.4 (dashed lines) correspond to *HI*_Nepi_ values of 0.25 and 0.6, respectively.

### Pollen longevity

The repeated measures ANOVA found that pollen viability decreased with time for both cytotypes (*P* < 0.0001). Viability of pollen from 4*x* flowers declined faster than that from 2*x* flowers over the 72 h period, as indicated by a significant interaction effect (*P* = 0.0023; Fig. 5; Supplementary Table S3). Despite the faster loss of viability of autopolyploid pollen, mean viability did not differ between cytotypes (*P* = 0.81). Consistent with the finding that pollen dehydration occurred before anthesis in both cytotypes, pollen of both still had > 60% viability after 72 hours.

**Figure 5.**
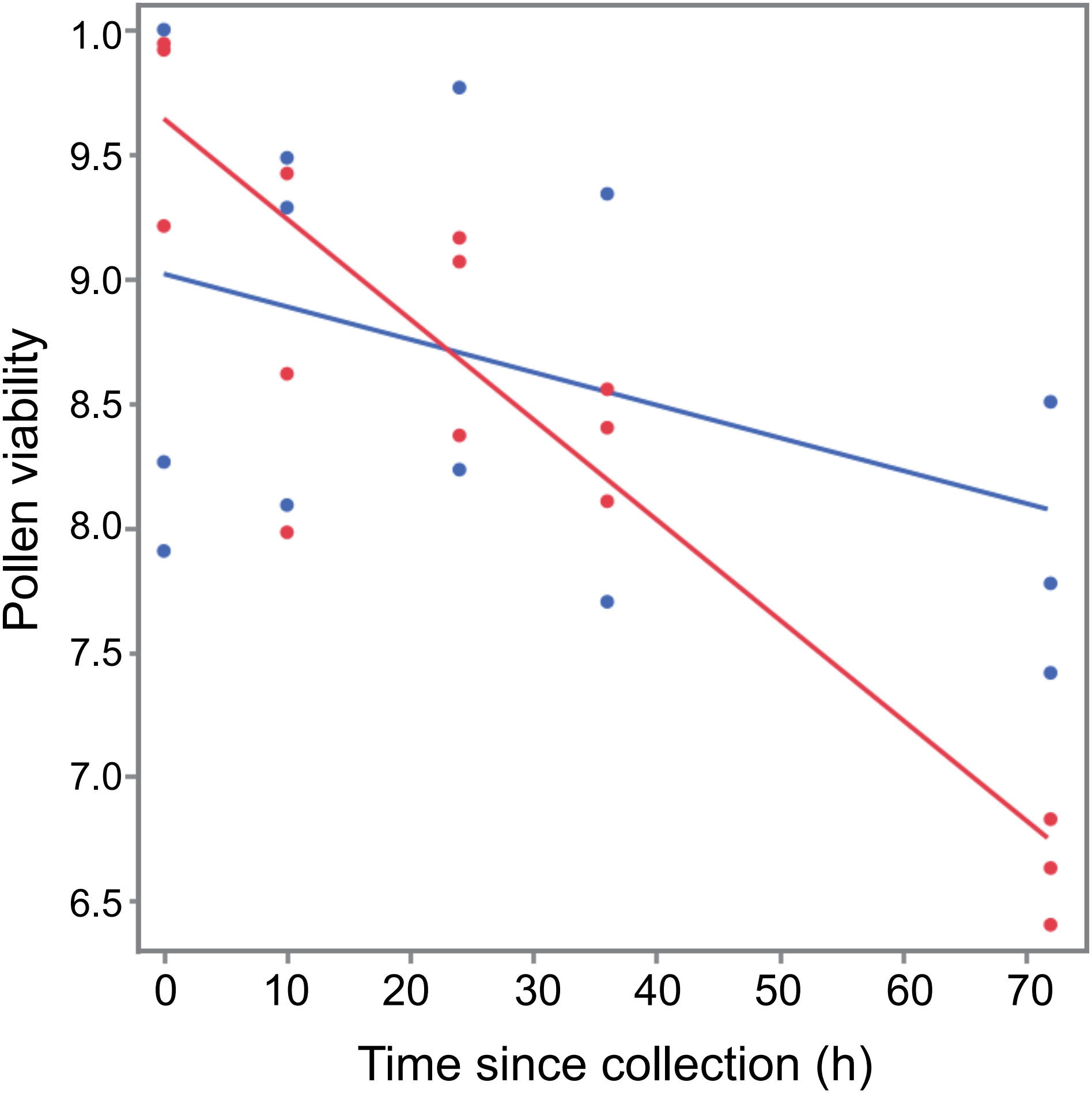
Pollen viability over time for diploid and tetraploid *Galax urceolata* plants. Regression lines and population means are blue for diploids and red for tetraploids.

### Floral bud growth rates

Floral buds at six developmental stages were sequentially larger from the inflorescence apex to the first opening buds, with positive log_10_-transformed slopes indicative of acropetal growth (*P* < 0.0001; Fig. 6; Supplementary Table S4). There was no evidence that the 2*x* and 4*x* log-slopes differed (interaction effect *P* = 0.92), and therefore buds on 2*x* and 4*x* inflorescences exhibited similar logarithmic growth trajectories (common log-slope, *β* = 0.1363 ± 0.0052). Within buds, anthers matured simultaneously, and in stage 5 buds, all 5 anthers were open in 89% of 2*x* and 90% of 4*x* flowers. Based on back-transformed, least squares means, tetraploid buds were 85% larger in volume than those of diploids (*P =* 0.05; Fig. 6).

**Figure 6.**
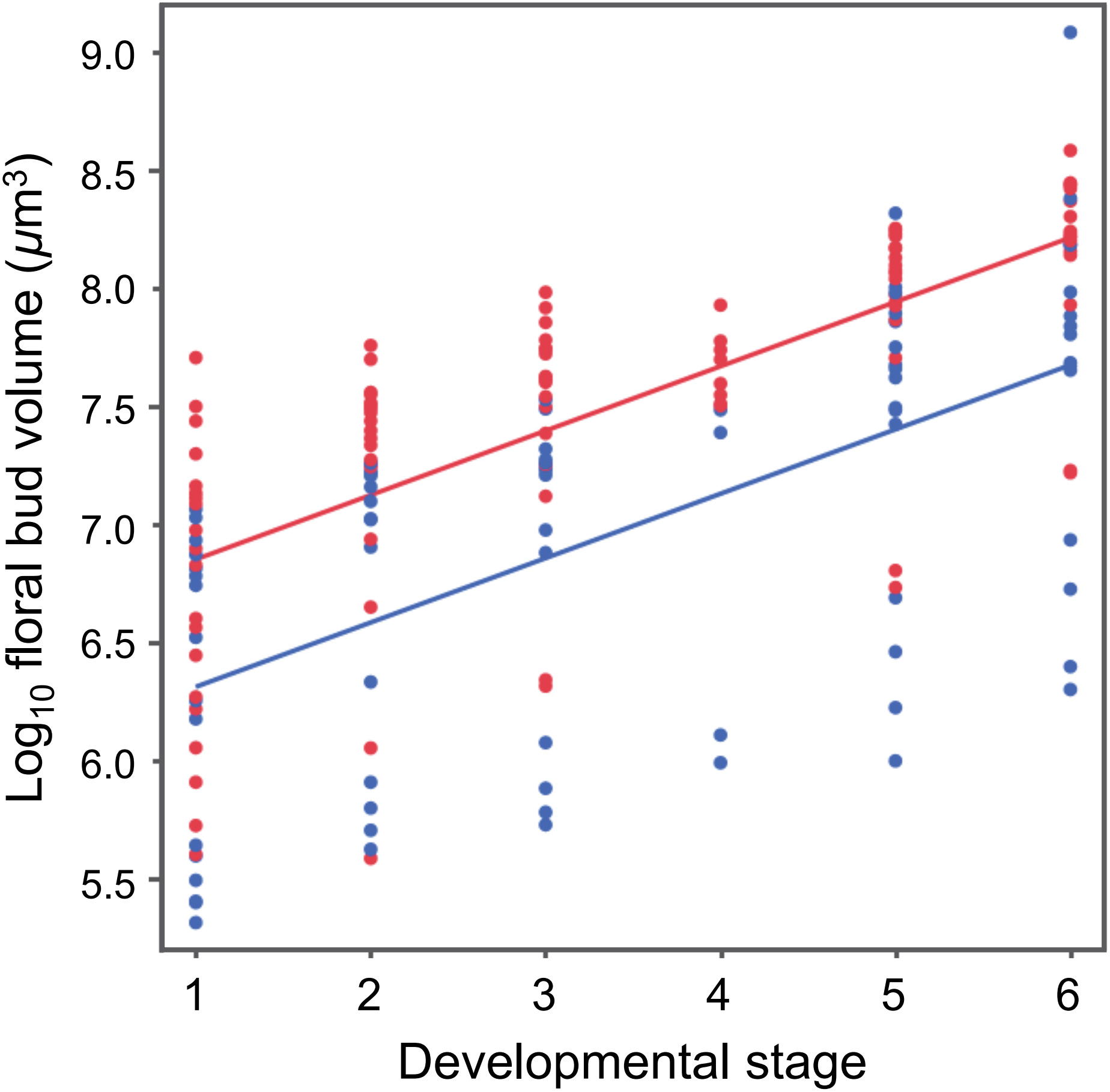
Floral bud volumes for 2*x* and 4*x Galax urceolata* inflorescences. Stage 1 is near apical bud, stage 6 is a just opened bud. Regression lines and markers are blue for diploids and red for tetraploids.

## Discussion

It has long been known that the pollen of angiosperms is dispersed in either a two-celled or a three-celled state (Elfving 1879; Strasburger 1884), and a striking pattern of repeated and seemingly unidirectional shifts from bicellular to tricellular states has been described for over 100 years (Schürhoff 1926; Brewbaker 1967). Yet, the causes and consequences of such variation have not been amenable to study on a microevolutionary scale. As Brewbaker (1967) noted from his own studies and a careful review of many others, “In no instance have strains or plants of a single species been distinguishable by their pollen nuclear [cell] number.” That statement extends to other more recent studies reviewed in Williams et al. (2014), Gan et al. (2025), and Li et al. (2025b). Thus, the pattern of intraspecific variation within *G. urceolata* is unique. Plants in diploid populations dispersed < 24% tricellular pollen per open anther, whereas plants in nearby descendant autotetraploid populations dispersed > 95% tricellular pollen. The progenitor-derivative relationship between diploid and autotetraploid cytotypes in *G. urceolata* suggests that the doubling of genome size is mechanistically linked to a shift from low frequency to nearly fixed production of tricellular pollen in autotetraploids.

### Polymorphism in pollen cell number segregates by plant and cytotype in G. urceolata

*Galax urceolata* is a mixed ploidy species, in which 2*x* and 4*x* plants have few morphological differences other than organ and cell sizes (Baldwin 1941; Nesom 1983). Yet the larger pollen of autotetraploids was almost entirely tricellular, in contrast to the predominantly bicellular pollen produced in nearby diploid populations. Importantly, elevation, temperature during development, population within cytotype, and floral developmental stage had only negligible effects on these differences. Since the percentage of tricellular pollen per anther in both cytotypes was nearly the same before flower opening as it was in older flowers, DA was strong and more or less anther-wide, preventing further divisions of generative cells before anthesis. The cause of DA in both cytotypes is attributed to dehydration – hydration indices of mature pollen indicate vegetative cells had low water content (Nepi et al. 2001; Franchi et al. 2011; Firon et al. 2012). Furthermore, mature pollen lacked large starch grains (pers. obsv.), an indicator of the conversion of starches to cytoplasmic sucrose that protect membranes during dehydration (Firon et al. 2012). Consistent with dehydration and metabolic quiescence, both 2*x* and 4*x* pollen had a relatively high longevity of > 3 days (Dafni and Firmage, 2000; Pacini and Dolferus 2019), based on the time required for viability to become reduced to 50% (Kumar, 1995). Because pollen DA occurred before anther opening, the greater percentage of tricellular pollen in autotetraploids cannot be due to environmental effects after anthesis or to collection artifacts.

Instead, both cytotypes tracked a similar environmental window for floral development, and at the time of flower opening, few pollen grains of diploids, but almost all of autopolyploids, had progressed to the tricellular stage. We attribute the shift to WGD and post-WGD evolution acting on pre-existing genetically based developmental timing in diploid cytotypes.

### The meaning of pollen cell number polymorphism in diploids-

In the past, polymorphism of pollen cell number was often dismissed because of typological approaches to taxonomy. Anthers within a flower are often combined to view pollen, but when properly described, polymorphism is always within the anther. Substantial frequencies of both phenotypes (say both > 20%) are rare, and even then, few flowers and plants are typically sampled (Williams et al. 2014). Thus, our finding that six diploid populations each had similar means of 18-26% tricellular pollen per open anther is noteworthy in itself. Polymorphism was noted in all three years of our fieldwork and also by Palser (1963). These results beg the question of what trait(s) governs polymorphism in diploids and why it seems to be stably maintained.

Intra-floral polymorphism has been attributed to adaptive phenotypic plasticity, for example as an evolved bet-hedging strategy (e.g., Lora et al. 2009; Li et al. 2025b). Adaptive plasticity and evolutionary strategies require a genetic basis for polymorphism, as also implied by calls to treat polymorphism as a third taxonomic state (Gan et al. 2025). For pollen, bet-hedging has been invoked as a response to uncertain timing of pollination, assuming a pollen performance-longevity trade-off (Lora et al. 2009). High longevity is associated with low water content, and strong competitive ability with high water content. Some species do produce pollen of both high and low water content in the same anther (Rutley et al. 2022), but not in association with pollen cell number. In *G. urceolata* diploids, both bicellular and tricellular 1*x* pollen were similarly desiccated and long-lived. In *Annona cherimola*, both bicellular and tricellular pollen had high water content, and so must also have similar, albeit short, longevities (Lora et al. 2012). Without variation in lifespan, longevity-performance trade-offs cannot explain polymorphism.

Polymorphism of pollen cell number might be advantageous on its own. Bet-hedging models generally view polymorphism from the perspective of the sporophyte, as in heteromorphic seed dormancy (Childs et al. 2010; Gianella et al. 2021). Sporophytic control of ovule/seed heteromorphism is evident because different morphs are produced in separate vascular-supplied organs, such as fruits, flowers, or ovules (megasporangia) within carpels (Gianella et al. 2021). If sporophytic control of heteromorphism is an evolved strategy, one should see a similar pattern for pollen, with bicellular pollen produced in some anthers (microsporangia) or flowers, and tricellular pollen in others. Yet there are no examples, even though heterostemony, heteranthery or sequential anther development are seen in many species. Sporophytic control of pollen polymorphism must instead occur by differentially affecting spore characters within a common locule, where there are fewer opportunities to control variability.

Differential timing of meiosis, positional variation in provisioning of pollen during early development, or differential dehydration of pollen in late development, are plausible options as continuous traits.

Polymorphism within an anther can also be generated by traits under gametophytic control, such as the speed of the pollen cell cycle, degree of programmed pollen dehydration, or the timing or presence/absence of pollen DA. The onset of gametogenesis in an anther is typically synchronous when all meioses are reductional (Maheshwari 1949; Bennett 1972, Shibuta et al. 2026), whereas asynchrony appears later in development (Webster and Rupert 1973; Carrizo-Garcia et al. 2017), as pollen gene expression begins to control individual pollen developmental rates (Eady et al., 1994; Nelms and Walbott 2022; Mizuta et al. 2025). Thus, the developmental stage at which pollen is dispersed is set by the intersection of anther control of onset (meiosis) and offset (tapetum degeneration, anther desiccation or opening), with pollen control of developmental rate and pollen DA timing. Generative cells of mature bicellular pollen are usually already in G_2_ or prophase of mitosis (Brewbaker 1967; Bino and Van Tuyl 1990; Shibuta et al. 2026). In *G. urceolata* diploids, most tricellular pollen was produced before anther opening, and only a small proportion afterwards. This means that both tricellular and bicellular pollen developed within the same time period within the same anther, and therefore that polymorphism reflects variation in pollen developmental rates. Pollen control is also implicated in the experiments on *A. cherimola*, in which the proportion of tricellular pollen per anther increased with temperature, but was uncorrelated with the timing of anther dehiscence (Lora et al. 2012).

The closely similar level of polymorphism in diploid anthers across diploid populations suggests genetics, not plasticity, is the main determinant of the timing of generative cell division relative to anther signaling for pollen dehydration. The diploid ancestor of *G. urceolata* almost certainly dispersed only bicellular pollen (see below), in which no generative cell divisions occurred before pollen dehydration and dispersal. The shift to partially overlapping periods of generative cell division and dehydration in extant diploid cytotypes could have occurred by delaying anther signaling or by accelerating pollen development or both. WGD and early polyploid evolution can also delay or accelerate pollen and anther development, but the outcome is more consequential when the average timing of generative cell division has already been shifted enough to produce polymorphism.

### Autopolyploidy and the shift to precocious sexual maturation of pollen

The 2*x* and 4*x* populations in this study are in close proximity, share a common gene pool, and autopolyploids were inferred to have originated at least 45 times, several within many of the same populations we studied (Servick et al. 2015). Parallel ancestor-descendant shifts to autotetraploidy and to near fixation of the tricellular state suggest a common mechanistic link.

There are at least two plausible heterochronic pathways to the origin of tricellular pollen by WGD and post-WGD evolution (Fig. 1). A reasonable expectation is that high pollen water content in *G. urceolata* autotetraploids could allow extended development to the tricellular stage. The detailed mechanistic studies of Lora et al. (2009; 2012) on diploid *Annona cherimola* found that high water content was the critical feature that enabled some bicellular pollen to reach the tricellular stage at higher temperatures or in older flowers. Furthermore, species with tricellular pollen typically do have high pollen water content, or higher water content than bicellular pollen when controlling for pollen size (Hoekstra and Bruinsma 1975; Franchi et al. 2011; Williams and Brown 2018). Pollen water content is positively correlated with pollen size and WGD initially approximately doubles pollen volume (Butterfass 1987; Williams 2026). Enlarged pollen has a smaller surface area-to-volume ratio, which slows the rate of passive dehydration (Boyle 2001).

For these reasons, the origin of tricellular pollen in *G. urceolata* autotetraploids might be contingent on the prior evolution of high pollen water content in either a diploid or a neo-autotetraploid ancestor.

Instead, we found that both progenitor (2*x*) and derivative (4*x*) populations in *G. urceolata* dispersed dehydrated pollen. The pollen of most angiosperms undergoes programmed dehydration in the anther and is metabolically quiescent at the time of pollen presentation and dispersal (Firon et al., 2012; Pacini and Dolferus, 2019). Dehydration of spores and pollen before dispersal is likely ancestral in extant land plants and flowering plants (Proctor et al. 2007), and is also the condition in 9 of only 10 species studied in Ericales (Pacini and Franchi 2020 for the exception). All reports for species in Diapensiaceae and its familial relatives, Styraceae, Simplocaceae, and Theaceae, describe pollen as bicellular (8 genera; refs in Williams et al., 2014). Only 9% of angiosperm species sampled to date have both tricellular and dehydrated pollen (eg., *Arabidopsis,* Moon et al., 2020; see Williams and Brown 2018). The rarity of such a combination likely reflects the difficulty of shifting an ancestrally bicellular, dehydrated condition to reach a later tricellular stage of development within the confines of fixed offset timing set by anther and pollen dehydration. In *G. urceolata,* autotetraploidy may have prolonged anther more than pollen development, since 4*x* anther length was isometric to other 4*x* floral parts in autotetraploids, whereas 2*x* pollen grains strongly reverted towards their haploid size after WGD (Williams et al. 2026). But since pollen precursor cell size is proportional to pollen size, size changes would more likely delay or advance both onset (meiosis) and offset (pollen DA) timing (Fig. 1). When earlier onset has been documented, earlier offset also occurred such that the duration of development was conserved (Minter and Lord 1983).

The simplest explanation for the shift from dehydrated, bicellular 1*x* to dehydrated, tricellular 2*x* pollen is that 2*x* pollen development became accelerated after WGD (Fig. 1c). The duration of anther development seems to be similar in both cytotypes, since flowering times overlapped at the same elevations (Barringer & Galloway, 2017) and floral bud growth rates were similar. Post-WGD pollen downsizing is ubiquitous and pollen size is proportional to sporogenous cell size, both of which shorten the total duration of pollen development (Williams 2026; Williams et al. 2026). Taken together, the similarity in bud growth rates, flowering times, and conservation of pollen dehydration, coupled with pollen downsizing and greater pollen production in 4*x* anthers, suggest that pollen of tetraploids has evolved precocious sexual maturity via acceleration of its cell cycles.

Bennett (1971) proposed that genome size (GS) has a “nucleotypic” component affecting, “… the rate of development indirectly, and independently of its informational content…”.

Importantly, the critical experimental evidence for the nucleotypic concept came from observing the duration of pollen development, from meiosis to maturity in the anther (Bennett 1971, 1972). Among species of the same ploidy level, pollen development was *longer* (slower) in species with larger GS, as expected (Bennett and Smith 1972). But pollen development was *shorter* (faster) in polyploid species relative to their diploid relatives (Bennett and Smith 1972). These results indicated that GS increase by itself enlarges cells and delays development, but if GS increase occurs by WGD, increased metabolic capacity can also allow the negative nucleotypic effects of larger cell size to be reversed. That reversal can rapidly restore or even exceed progenitor developmental speed is shown in *Secale cereale,* in which pollen maturation in the 2*x* cytotype took 16.0 days but in the 4*x* cytotype only 11.5 days (Bennett and Smith 1972).

Evolutionary response to nucleotypic effects must be especially important for pollen - the vegetative cell of the male gametophyte has evolved the highest metabolic rate of any cell type (Dickinson 1965; Rounds et al. 2011; Selinski and Scheibe 2014; Liu et al. 2022). Cell cycle speed is known to be tightly linked to biosynthetic rates (Hessen et al. 2013; Diehl et al. 2024), which are also under directional selection because of the pervasive effects of pollen competition (Mulcahy and Mulcahy 1987; Walsh and Charlesworth 1992; Mazer et al. 2010). Pollen tube respiration rates are difficult to measure directly, but pollen tube tip growth rate (PTGR) is widely used as an estimate of pollen “vigor” (Hoekstra 1983; Snow and Spira 1991). In *Arabidopsis arenosa*, synthetic autotetraploids had slower PTGRs relative to their diploid progenitors, whereas wild autotetraploids had reverted to similar PTGRs as diploids (Westermann et al. 2024). Since polyploids have wider pollen tubes than diploids, it takes a higher bioenergetic rate to advance the tube tip a similar distance. Thus, PTGR in a polyploid reflects a higher metabolic rate than its equivalent in a diploid (Williams and Oliveira 2020).

Both intraspecific tetraploids and established polyploid species have similar or faster PTGRs relative to diploids, which indicates a strong bias to evolving faster biosynthetic rates after WGD (Reese and Williams 2019). Taken together, these results suggest that pollen metabolic evolution after WGD is biased toward faster-than-haploid development, from their cell cycles in the anther to the growth of pollen tubes through the style to the ovary.

Anatomical studies have not shown much effect of WGD on pollen energetics, based on comparisons of development of viable 2*x* pollen of early generation autotetraploids to their intraspecific, diploid progenitors (*Citrus,* Lora et al. 2022; *Euphorbia dulcis*, Murgia et al. 1987; *Oryza sativa,* He et al. 2010; Wu et al. 2014). But in *Oryza sativa* cultivars, Wu et al. (2014) found that 81% of 1,251 differentially expressed genes (DEGs) were upregulated in 2*x* relative to 1*x* pollen (Wu et al. 2014). Upregulation is consistent with dosage effects (Baduel et al. 2018), and many of the DEGs fell into metabolic or cell cycle functional classes. Late microgametogenesis is driven by haploid gene expression (Nelms and Walbott 2022; Simonini 2025), and genes involved in the division of the generative cell to form two sperm also have gametophytic inheritance (Durbarry et al. 2005; You et al. 2021; Arias et al. 2022).

Shifts in timing of sperm formation involve an interplay between material costs of mitosis/cytokinesis and biosynthetic rates (Hessen et al. 2010). In polyploid species with bicellular pollen, the timing of generative cell division in the pollen tube can occur earlier or later than in their diploid relatives (Dana and Datta 1961; Williams et al. 1999), but in either case, energy for pollen tube growth is temporarily devoted to generative cell division. Tricellular pollen bears that cost in the anther and is therefore more competitive during pollen tube growth. The costs of producing pollen in 4*x G. urceolata* cytotypes are higher in terms of both pollen volume and pollen number and at the flower and plant level (Williams et al. 2026). *G. urceolata* autotetraploids have thus increased their male function via both greater pollen production and via increased post-pollination performance via larger pollen size and the tricellular condition.

### Genome size and the tricellular-by-polyploidy hypothesis

Minimum generation time of sporophytes has been positively correlated with DNA content, such that large genome size increasingly precludes the evolution of short life cycles (Bennett 1972; Knight et al. 2005). Elfving (1879) and Strasburger (1884) long ago noted that tricellular pollen is most common in sporophytes with rapid and/or time-limited life cycles (Brewbaker 1967). Fast physiological performance and high metabolic rates are associated with short lifespans and small genome sizes across plants in general (Cavallier-Smith 1978; Knight et al., 2005; Hessen et al. 2010; Doyle and Coate 2019; Bureš et al., 2024; Givnish 2024). Male gametophyte lifespans also vary, and tricellular pollen is overrepresented in those with the shortest lifespans and fastest PTGRs (Williams and Reese 2019).

If the nucleotypic consequences of increased cell size and slower development are maladaptive, then evolution after WGD will be biased to reversion – to reduced cell size, increased cell number, accelerated growth and development, and/or ultimately to reduced genome size. In *G. urceolata* autotetraploids, we inferred that after WGD, 67% of the doubled volume of neo-2*x* pollen was lost and 2*x* pollen production became faster (Williams et al. 2026), coupled with faster 2*x* pollen cell cycles (this study). Pollen downsizing and accelerated development were not accompanied by substantial monoploid genome size reduction in 4*x G. urceolata*, or in 12 of 15 other mixed ploidy species (Williams 2026). Thus, the bias to reversion (faster and smaller) of nucleotypic traits after WGD in young polyploids must occur primarily by changes in gene expression and regulation and/or selection on pre-existing (but amplified) genetic variation, not by genome downsizing.

Given repeated origins of both autotetraploidy (Servick et al. 2015) and tricellular pollen in our 4*x* study populations, it seems likely that tricellular-by-polyploidy is a recurrent response to WGD in other lineages as well. To our knowledge, no other study has reported pollen cell numbers for both diploid and tetraploid cytotypes in a mixed ploidy species. But at the species level, Mathew and Phillip (1986) reported an association between tricellular pollen, increased aperture number, and polyploidy in derived groups of Rubiaceae. Erdtman (1952) also reported an association between tricellular pollen and doubled aperture number in Lamiaceae. Increased pollen aperture number is a known correlate of polyploidy in synthetic and young autotetraploids (Williams 2021), as well as in diploid pollen of *G. urceolata*.

The finding of derived instances of tricellular pollen in both polyploid species and an intraspecific tetraploid supports our original hypothesis that accelerated gametophytic cell cycles could evolve in polyploids, resulting in fixation of the tricellular state. Though we did not have synthesized autotetraploids as a model for the direct effects of WGD, acceleration and precocious maturation are the opposite of what is seen in other early generation, synthetic autotetraploids (Muntzing 1936; Porturas et al. 2019; Westermann et al. 2024). Acceleration of development evolves after WGD, even if very soon afterwards during fertility restoration. The capacity for acceleration to evolve also differs from sporophyte to gametophyte. Biosynthetic or signaling pathways are more likely to be limited by dosage-sensitive genes in haploid than in diploid phases. As such, the evolution of accelerated development of 2*x* pollen is consistent with the genome balance hypothesis, which suggests that WGD provides increased transcriptional capacity for dosage-sensitive metabolic networks, leading to heterosis (Birchler and Veita 2021).

It is often said that many of the world’s weeds and invasive species are polyploids, but polyploids with small genome sizes (Kuester et al. 2013; Suda et al. 2013; Bureš et al. 2026). Many, if not most of these, have rapid life cycles (Bennett 1972) and tricellular pollen (Williams and Reese 2019). The independent origins of tricellular pollen in polyploid species in Rubiaceae and Lamiaceae occurred in groups with small genome sizes – mean 2C GS = 1.97 pg in Rubiaceae, 2.54 pg in Lamiaceae (Leitch et al. 2019), and 2C = 2.29 in diploid *G. urceolata* (Williams et al. 2026). These values are below the most recently published median 2C genome size of 2.68 pg for angiosperms (Bureš et al. 2026). The metabolic advantages of polyploidy occur at the cell level, associated with greater transcriptional capacity needed to support the nucleotypic disadvantages of larger cell size. Pollen downsizing after WGD is widespread and independent of genome downsizing (Williams 2026). Downsizing enables a more efficient metabolism, capable of faster cell growth and development. Directional selection on pollen performance is pervasive, but the magnitude of response after WGD must depend in part on genome size. In groups with small GS, polyploids can more easily evolve performance rates that exceed those of their diploid progenitors, because the greater costs of large GS are limiting. In sum, both the constraints of large genomes and the advantages of small genomes predict species with tricellular pollen will have smaller GS than species with bicellular pollen. Because selection on GS occurs in pollen before its sporophyte descendant, the small and short-lived flowering plant male gametophyte may also constrain sporophyte genome size evolution.

## Conclusions

Most cases of intraspecific variation in pollen cell number can be attributed to either environmental or developmental variation, whereas we know of no study that reports a heritable mechanism for the origin of the tricellular state in any plant, population, or taxon. Polyploidy affects different cell types differently, and its largest effects might be on cell lineages with the longest duration of development, such as those of sporophytic pollen precursor cells and gametophytic pollen grains (Bennett 1972). Genome size increase by itself slows pollen development, but both tetraploid species and intraspecific autotetraploid cultivars (Bennett and Smith 1972) and wild autotetraploid populations of *G. urceolata* have evolved faster pollen development than their diploid progenitors. In species with bicellular pollen, the consequence of acceleration can be precocious sperm formation within the pollen grain before dispersal. Given the evidence for widespread ancient WGDs in angiosperms, polyploidy may have often provided a pathway to faster reproductive development and shorter life cycles. As a result, many diploid species with small genomes may owe their tricellular pollen to ancient WGDs, even if diploidization and genome downsizing now obscure that history.

## Acknowledgements

The authors are grateful for help in the field and lab from Kelly Oxborrow, Layla Dishman, and Arthur V Williams. We also thank Jessica Budke, Dusty Prater, and Jacob Suissa for helpful comments on the manuscript. The UTK Office of Undergraduate Research provided a summer stipend to KO, and the UTK herbarium a Breedlove award to TB. We also thank the US National Park Service and the NC Division of Parks and Recreation for granting access to field sites.

## Author contributions

JHW and TB conducted fieldwork and labwork, analyzed data, and wrote the manuscript.

## Supplementary data

**Figure S1.**
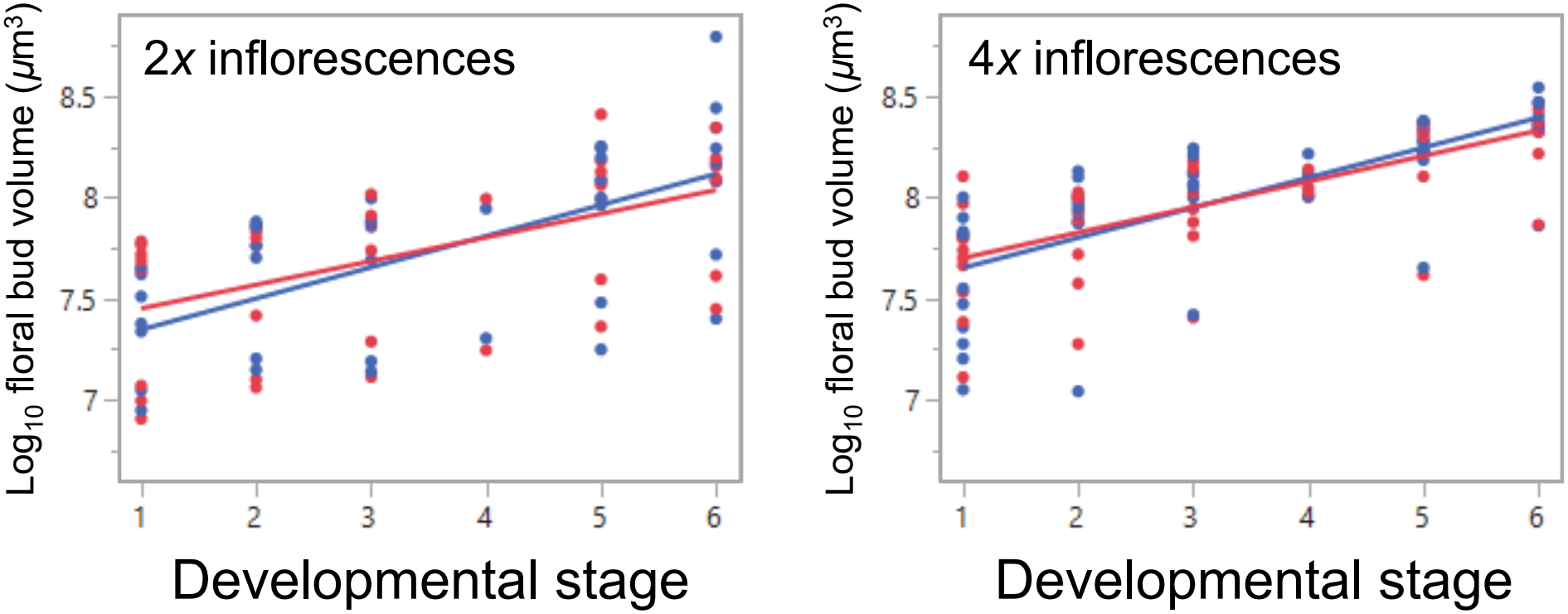
Floral bud volumes on 2*x* and 4*x Galax urceolata* inflorescences, from apex (stage 1) to just opened buds (stage 6). Regression lines and markers are blue for first (0 h), and red for second (48 h), collections. Within each ploidy, 95% confidence intervals of 0 and 48 h slopes and intercepts broadly overlapped. After dropping the interaction effect in each, common slopes were: *β*_2*x*_ = 0.1353 {0.0945, 0.1761} and *β*_4*x*_ = 0.1371 {0.1120, 0.1622}.

**Table S1a.** ANOVA (full model) analysis on proportion of pollen per flower at the tricellular stage (*R^2^*_adj._ *=* 0.95).

| Fixed effects | *DF* | *Denominator DF* | *F* ratio | Prob > *F* |
|---|---|---|---|---|
| Ploidy | 1 | 11.01 | 592.021 | **< 0.0001** |
| Stage | 3 | 615.40 | 25.349 | **< 0.0001** |
| Ploidy*stage | 3 | 615.40 | 1.0474 | 0.3710 |
| HDD | 1 | 7.801 | 2.5253 | 0.1517 |
| HDD*ploidy | 1 | 7.801 | 0.0749 | 0.7915 |
| Elevation | 1 | 6.844 | 1.5920 | 0.2483 |
| Elevation*ploidy | 1 | 6.844 | 0.1047 | 0.7559 |

**Table S1b.** Random effects in ANOVA (full model) analysis on proportion of pollen per flower at the tricellular stage.

| Random Effect | Var Ratio | Var Component | 95% Lower | 95% Upper | Percent of Total |
|---|---|---|---|---|---|
| Plant[ploidy] | 0.986122 | 0.007954 | 0.005973 | 0.009935 | 46.437 |
| Population[ploidy] | 0.137461 | 0.001109 | -0.000720 | 0.002940 | 6.473 |
| Residual |  | 0.008066 | 0.007235 | 0.009050 | 47.090 |
| Total |  | 0.017129 | 0.014711 | 0.020198 | 100 |

**Table S2.**
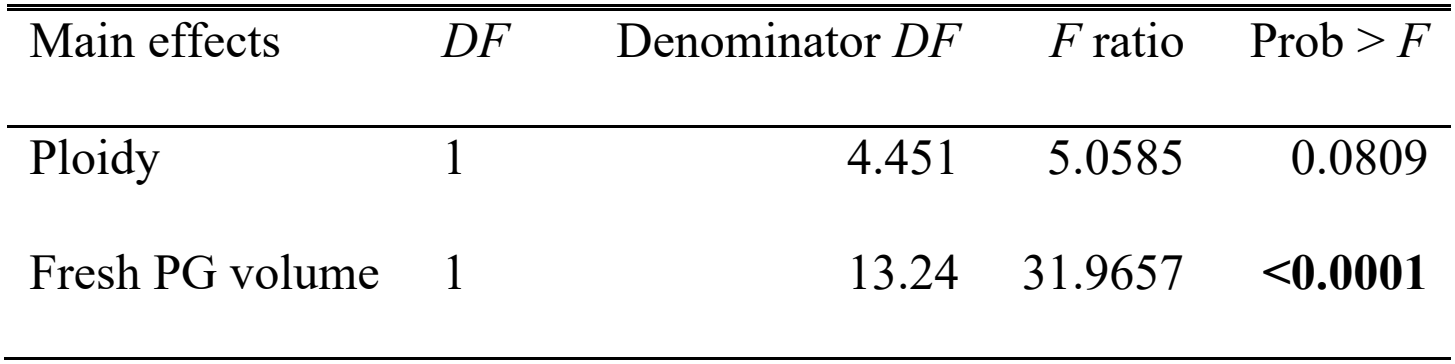
Analysis of hydration indices of 2*x* and 4*x* plants. Fresh volume of pollen (PG) was used as a covariate. The interaction effect was *P =* 0.758 and was dropped from the model. Reduced (same slopes) model, *R^2^*_adj._ *=* 0.68.

| Main effects | *DF* | Denominator *DF* | *F* ratio | Prob > *F* |
|---|---|---|---|---|
| Ploidy | 1 | 4.451 | 5.0585 | 0.0809 |
| Fresh PG volume | 1 | 13.24 | 31.9657 | **<0.0001** |

**Table S3.** Analysis of longevity and viability by ploidy and time (*R^2^*_adj._ *=* 0.78). The 95% confidence limits on the random effect of population nested within ploidy included zero: {-0.001582, 0.006154}.

| Main effects | *DF* | Denominator *DF* | *F* ratio | Prob > *F* |
|---|---|---|---|---|
| Ploidy | 1 | 4.119 | 0.1426 | 0.7244 |
| Time | 1 | 20.13 | 52.2358 | **< 0.0001** |
| Ploidy*Time | 1 | 20.13 | 12.1975 | **0.0023** |

**Table S4.**
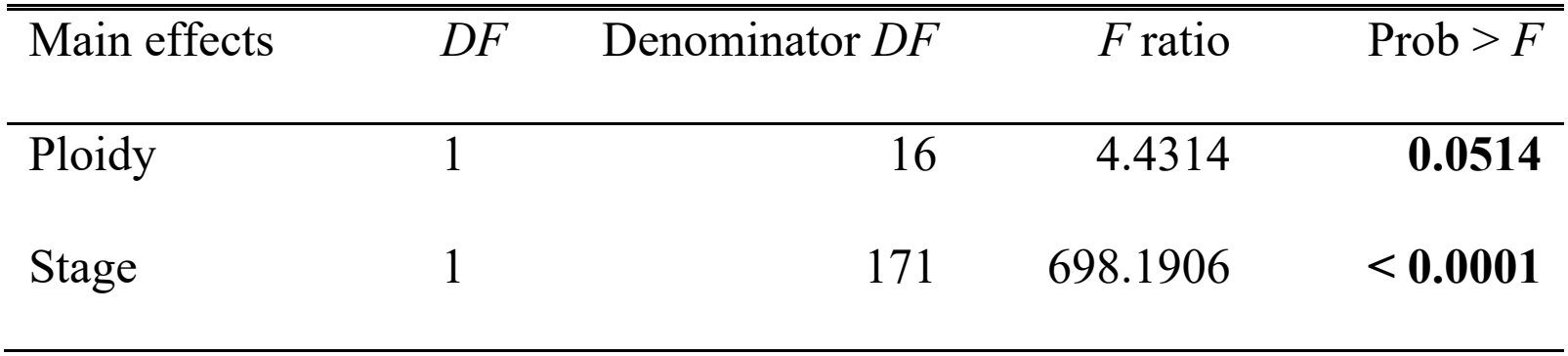
Analysis of bud volumes by ploidy and developmental stage (reduced model, *R^2^*_adj._ *=* 0.91).

| Main effects | *DF* | Denominator *DF* | *F* ratio | Prob > *F* |
|---|---|---|---|---|
| Ploidy | 1 | 16 | 4.4314 | **0.0514** |
| Stage | 1 | 171 | 698.1906 | **< 0.0001** |

